# Adenosine Agonist BAY 60-6583 Restricts HIV-1 Reverse Transcription in Human Macrophages via p21- and PP2A-B55α-Mediated SAMHD1 Dephosphorylation

**DOI:** 10.64898/2026.11.28.769776

**Authors:** Rosana Wiscovitch-Russo, Whitney Bruchey, Qian Chen, Jordan Metz, Ming Hao, Thoai Dotrang, Adam Rupert, Sylvain Laverdure, Weizhong Chang, Tomozumi Imamichi, Hongyan Sui

## Abstract

BAY 60-6583, a selective A2B adenosine receptor (A2B AR) agonist, exhibits anti-inflammatory properties, but its role in macrophage-intrinsic antiviral immunity remains unclear. Here, we investigated its anti-HIV-1 activity and underlying mechanisms in human monocyte-derived macrophages (MDMs). BAY 60-6583 dose-dependently inhibited infection by VSV-G-pseudotyped HIV-1 and CCR5-tropic HIV-1 AD8, achieving approximately 90% inhibition at 10 µM. A2B AR antagonism reversed this effect, supporting receptor-dependent antiviral activity. BAY 60-6583 did not considerably affect CD4/CCR5 expression, viral binding, or fusion, but markedly reduced late reverse transcription products without directly inhibiting HIV-1 reverse transcriptase. Mechanistically, BAY 60-6583 rapidly activated cAMP/PKA signaling and promoted early accumulation of phosphorylated p21, followed by sustained SAMHD1 dephosphorylation. siRNA-mediated p21 depletion attenuated SAMHD1 dephosphorylation and partially restored HIV-1 infection in MDMs. Notably, p21 knockout completely abolished BAY 60-6583-mediated HIV-1 inhibition in THP-1-derived macrophages, establishing a critical role for p21. Furthermore, pharmacological inhibition of PP2A activity or siRNA-mediated depletion of PP2A-B55α attenuated SAMHD1 dephosphorylation and partially restored viral infection. Together, these findings identify BAY 60-6583 as a novel inhibitor of HIV-1 reverse transcription and implicate an A2B AR–cAMP/PKA signaling pathway involving p21 and PP2A-B55α in regulating SAMHD1 phosphorylation. This study highlights pharmacological activation of macrophage-intrinsic antiviral restriction as a potential host-directed strategy against HIV-1.

**Highlights:**

- BAY 60-6583 potently restricts HIV-1 infection in primary human macrophages.
- BAY 60-6583 suppresses HIV-1 reverse transcription without affecting viral entry.
- BAY 60-6583 promotes SAMHD1 T592 dephosphorylation.
- p21 and PP2A-B55α contribute to BAY 60-6583-mediated HIV-1 restriction.

**Graphical abstract:** 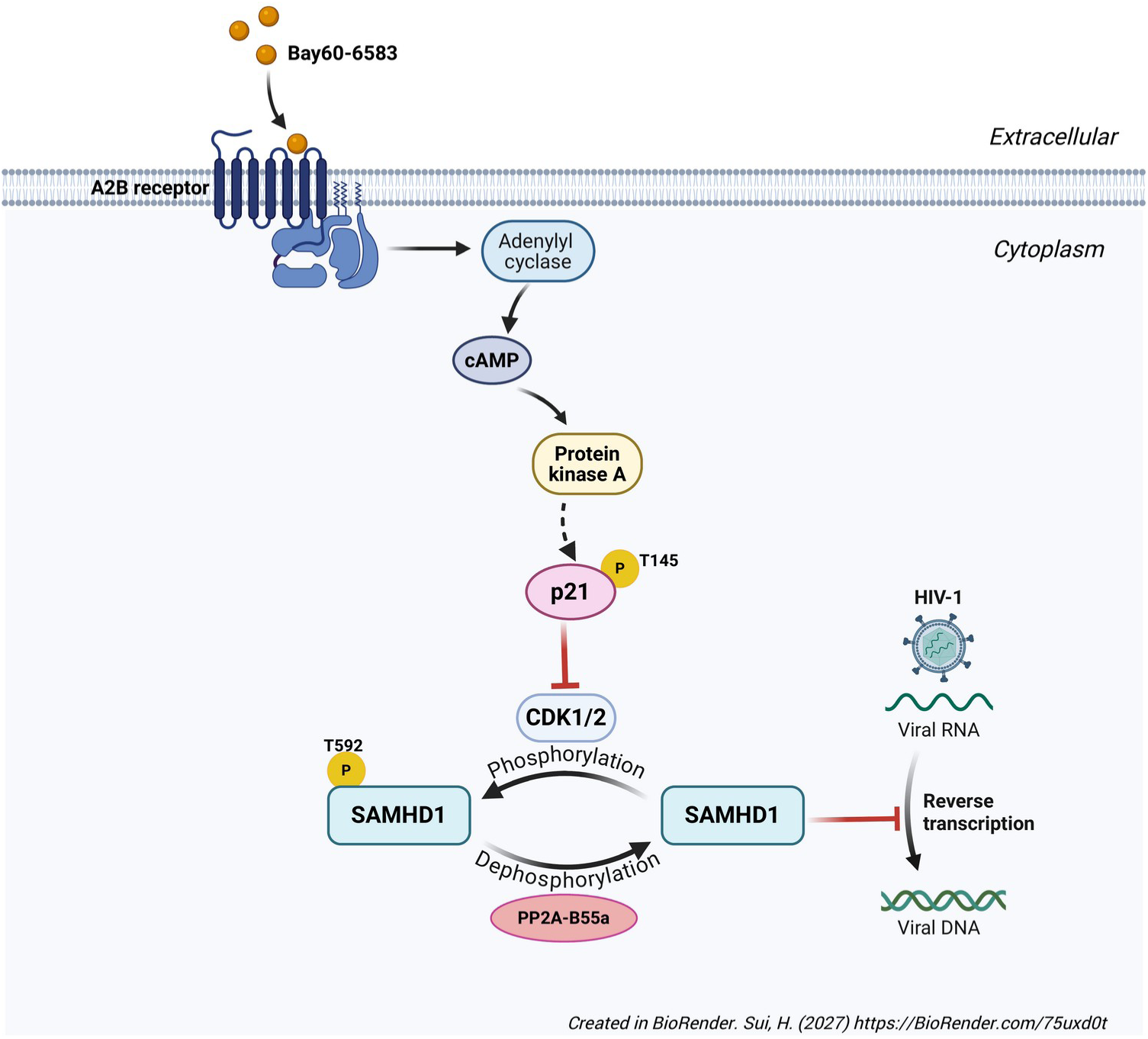

## 1. Introduction

Despite substantial advances in antiretroviral therapy (ART), human immunodeficiency virus type 1 (HIV-1) infection remains a major global health challenge, highlighting the continued need for novel antiviral agents and therapeutic strategies (Carter et al., 2026). Although current ART effectively suppresses viral replication, it does not eliminate persistent viral reservoirs (McMyn et al., 2023; Siliciano and Siliciano, 2022). In addition to CD4+ T lymphocytes, macrophages are important cellular targets of HIV-1 and contribute to viral dissemination, persistence, and chronic inflammation (Kruize and Kootstra, 2019). Their relatively long lifespan and ability to survive HIV-1 infection make them particularly relevant to HIV-1 pathogenesis (Kruize and Kootstra, 2019). Furthermore, macrophages possess intrinsic antiviral defense mechanisms that can restrict HIV-1 replication at different stages of the viral life cycle (Hrecka et al., 2011; Laguette et al., 2011; Mouzakis et al., 2025). Therefore, identifying host-directed approaches that enhance macrophage-intrinsic antiviral restriction may provide new opportunities to complement existing antiretroviral therapies.

Host-encoded restriction factors constitute an essential component of intrinsic immunity against HIV-1 infection by targeting distinct stages of the viral life cycle (Sheehy et al., 2002). Several restriction factors, including APOBEC3G, TRIM5α, tetherin (BST2), and sterile alpha motif and HD domain-containing protein 1 (SAMHD1), have been identified as important regulators of HIV-1 replication. APOBEC3G interferes with viral reverse transcription through cytidine deamination and deaminase-independent mechanisms (Iwatani et al., 2007), whereas TRIM5α targets incoming viral capsids (Stremlau et al., 2004) and tetherin restricts the release of newly formed virions (Neil et al., 2008). Among these factors, SAMHD1 plays a particularly important role in restricting HIV-1 infection in myeloid cells, including macrophages, primarily by limiting the intracellular deoxynucleoside triphosphate (dNTP) pool required for viral reverse transcription (Laguette et al., 2011; Lahouassa et al., 2012). The antiviral activity of SAMHD1 is regulated by its phosphorylation status, particularly at threonine 592 (T592), with dephosphorylated SAMHD1 generally associated with enhanced HIV-1 restriction (Cribier et al., 2013; White et al., 2013). Therefore, cellular signaling pathways that regulate SAMHD1 phosphorylation may represent potential targets for enhancing macrophage-intrinsic antiviral defense.

Adenosine is an endogenous purine nucleoside that plays an important role in regulating inflammation, immune responses, and tissue homeostasis (Haskó et al., 2018; Kumar, 2013). Under conditions of cellular stress, tissue injury, or hypoxia, extracellular adenosine levels increase and modulate cellular functions through four G protein-coupled adenosine receptors (ARs): A1, A2A, A2B, and A3 (Borea et al., 2018; Pasquini et al., 2021). These receptors activate distinct intracellular signaling pathways. A1 and A3 receptors primarily inhibit adenylyl cyclase, whereas A2A and A2B receptors stimulate adenylyl cyclase, leading to increased levels of intracellular cyclic adenosine monophosphate (cAMP) and activation of protein kinase A (PKA)-dependent signaling pathways (Borea et al., 2018; Jacobson and Gao, 2006). Adenosine receptor signaling regulates diverse physiological processes, including inflammatory responses and immune cell functions. Consequently, selective AR agonists and antagonists have attracted considerable interest as potential therapeutic agents (Jacobson and Gao, 2006).

Among the four adenosine receptor subtypes, the A2B adenosine receptor (A2B AR) has emerged as an important regulator of macrophage activation and inflammatory responses (Chen et al., 2009). BAY 60-6583, a selective A2B AR agonist, has demonstrated anti-inflammatory and cardioprotective effects in several experimental models (Chen et al., 2009; Tian et al., 2015). In our previous study, we demonstrated that BAY 60-6583 promotes polarization of human macrophages toward an M2-like phenotype, accompanied by alterations in macrophage-associated transcriptional profiles (Imamichi et al., 2025). These findings suggest that A2B AR activation can influence macrophage functional states. However, the molecular mechanisms by which BAY 60-6583 regulate macrophage-intrinsic antiviral restriction remain incompletely understood.

In the present study, we investigated the antiviral activity of BAY 60-6583 against HIV-1 in human primary monocyte-derived macrophages and examined the molecular mechanisms underlying its inhibitory effects. Our findings identify an A2B AR-associated signaling pathway involving cAMP/PKA activation, p21 regulation, and PP2A-B55α-dependent SAMHD1 dephosphorylation that contributes to the restriction of HIV-1 reverse transcription in macrophages.

## 2. Materials and Methods

### 2.1 Cells and Reagents

Peripheral blood mononuclear cells (PBMCs) were isolated from healthy donor leukopacks (NIH Blood Bank, Bethesda, MD, USA). CD14^+^ monocytes were purified using CD14 MicroBeads (Miltenyi Biotec). To generate monocyte-derived macrophages (MDMs), CD14^+^ monocytes (1 × 10^7^ cells per 10-cm dish) were differentiated for 7 days in macrophage serum-free medium (Thermo Fisher Scientific) supplemented with 25 ng/mL M-CSF (R&D Systems) and subsequently maintained in D10 medium (DMEM with 10% FBS). CD4^+^ T cells were isolated from the CD14^-^ PBMC fraction using CD4 MicroBeads (Miltenyi Biotec) and activated with 5 µg/mL phytohemagglutinin (PHA; Sigma-Aldrich) for 3 days in R10 medium (RPMI 1640 with 10% FBS). Immature dendritic cells (iDCs) were differentiated by culturing CD14^+^ monocytes (0.5 × 10^6^ cells/mL) for 7 days in RP10 with 50 ng/mL GM-CSF and 50 ng/mL IL-4 (R&D Systems). The human monocytic THP-1 and HEK293T cell lines was obtained from the American Type Culture Collection (ATCC), while p21-knockout (p21-KO) THP-1 cell lines were kindly provided by Dr. John H. Sharifi (Marcelino et al., 2026). The THP-1 cells, wild-type and knockout, were treated with 15 ng/mL phorbol 12-myristate 13-acetate (PMA), followed by a 24-h recovery period in PMA-free medium before subsequent experiments. Overall, the MDMs and HEK293T were maintained in DMEM medium, while CD4^+^ T cells, iDCs, THP-1 and p21-KO THP-1 cells were maintained in RPMI 1640 medium. The DMEM and RPMI 1640 mediums were supplemented with 10 mM HEPES, 50 µg/mL gentamicin and either 2% or 10% fetal bovine serum (FBS) and are referred to as D2 and D10 or R2 and R10 medium, respectively. All cell types were grown at 37 °C in a humidified atmosphere containing 5% CO_2_. BAY 60-6583 (2-[[6-amino-3,5-dicyano-4-[4-(cyclopropylmethoxy)phenyl]-2-pyridinyl]thio]acetamide) was obtained from Cayman Chemical (Cat#17127). Inhibitors, GS-6201 (MilliporeSigma, Cat# SML3640) and Okadaic acid (OA; Cell Signaling Technology, Cat# 5934), were used to evaluate the involvement of A2B receptor signaling and PP2A phosphatase activity in SAMHD1 dephosphorylation. All siRNAs are purchased from Horizon Discovery (Lafayette, CO), those Acell 2.0 siRNA reagents are non-targeting pool (D2-001910-10-05), Human PPP2R2A siRNA (E2-004824-01-0010), and Human CDKN1A siRNA (E2-003471-01-0010).

### 2.2 Viruses

Recombinant R5 HIV (HIV-AD8) was prepared using a plasmid encoding full-length HIV (pAD8) as described in (Theodore et al., 1996). VSV-G-pseudo typed HIV-luciferase virus (HIV-Luc-V) was prepared by co-transfecting with pNL4-3ΔEnv-Luc and pLTR-VSVG plasmids at a 2:1 ratio(Chang et al., 1999) (Connor et al., 1995; He et al., 1995). VSV-G-pseudotyped containing BlaM-Vpr (HIV-VSVG-BLaM) was prepared by co-transfecting with NL4-3Δenv, pCMV-VSV-G, pCMV-BlaM-Vpr, and pAdvantage plasmids at a 5:1:2:1 ratio as described in (Schaeffer et al., 2004). All plasmids were transfected into HEK293T cells using the TransIT-293 transfection reagent (Mirus Bio, Cat# 2704) and Opti-MEM I medium (Thermo Fisher Scientific, Cat# 31985-062) according to manufacturer’s instructions. The virus particles were isolated and quantified as previously described (Sui et al., 2025).

### 2.3 HIV-1 single round infection and replication assay

HIV-1 infection assay was performed using HIV-AD8 (replication competent) and HIV-Luc-V (single round infection) to evaluate the antiviral effects of BAY 60-6583 pre- and post-infection on MDMs. Briefly, the macrophages were seeded onto 24-well plate (3×10^5^ cells/well) in D10 medium. The macrophages were infected with 1500 TCID_50_ /10^6^ cells of HIV-AD8 or 100∼500 ng p24/mL of HIV-Luc-V in D2 medium at 37 °C for 2 hours while shaking. Afterwards, the infected cells were washed three times with D10 medium and maintained in culture for the duration of the experiment. For HIV-Luc-V infected macrophages, the cells were lysed and measured luciferase activity using Promega Glo Lysis Buffer (Cat# E2661) Bright-Glo Reagent (Cat# E2610). Additionally, total protein concentration is used to normalize HIV-1 luciferase activity using Micro BCA Protein Assay (Thermo Fisher Scientific, Cat# 23235). The p24 protein concentration in the HIV-AD8 infected macrophage supernatant was measured using the Alliance HIV-1 P24 antigen ELISA kit (Revvity, Cat# NEK050) according to the manufacturer’s instructions. Absorbance was measured on Tecan Spark Plate Reader (Morrisville NC).

### 2.4 HIV-1 virus binding assay

Controls and BAY 60-6583 pretreated MDMs in 24-well plate (3×10^5^ cells/well) were incubated with 1500 TCID_50_ of HIV-AD8 or 500 ng/mL of HIV-Luc-V in D2 medium at 4 °C for 2 hours while shaking. Afterwards, the infected cells were washed three times with cold 1X phosphate-buffered saline (PBS), then lysed with 1X RIPA Lysate Buffer (Thermo Fisher Scientific, Cat# 89900) supplemented with1X phosphatase and protease inhibitors on ice for 10 minutes and centrifuge at maximum speed for 10 minutes at 4 °C. Virus p24 concentration was determined using the Alliance HIV-1 P24 antigen ELISA kit.

### 2.5 HIV-1 virus fusion assay

Controls and BAY 60-6583 pretreated MDMs in 24-well plate (3×10^5^ cells/well) were incubated with 500 ng/mL of HIV-VSVG-BLaM in D2 medium at 37 °C for 2 hours while shaking. After infection, the macrophages were washed three times with warm 1X PBS and stained with LiveBLAzer FRET - B/G Loading Kit with CCF2-AM (Thermo Fisher Scientific, Cat# K1032) for 1 hour at 37 °C with gentle agitation. The macrophages were washed three times with warm 1X Dulbecco’s PBS (DPBS) and then detached with Accutase (Thermo Fisher Scientific, Cat# 00-4555-56). The detached macrophages were pelleted at 500 ×g for 5 minutes and resuspended in 1% bovine serum albumin (BSA) prior to running on ImageStream X Mark II Imaging Flow Cytometer and analyzed using IDEAS software (version 6.4) (Cytek Biosciences, Fremont, CA, USA).

### 2.6 Fluorescence-activated cell sorting (FACS) analysis

The macrophages were seeded onto 6-well plate (1×10^6^ cells/well) in D10 medium to include control and 25 µM BAY 60-6583 pretreated samples. After two days pretreatment, the macrophages were washed with DPBS and detached with Accutase. Subsequently, the cells were blocked using Fc Receptor Blocker (Innovex Biosciences, Richmond, CA, USA) at room temperature for 30 minutes while protected from light, then washed twice by pelleting at 500 ×g for 5 minutes and resuspended in 2% BSA and 0.5% sodium azide (NaN3) in DPBS (DPBS-BSA-NaN3). Then incubated at room temperature for 15 minutes while protected from light with the following antibodies and respective isotype controls: CD4 (Fluorochrome BV421; BioLegend, Ca# 317434) and isotype control (Fluorochrome BV421; BioLegend, Ca# 400158), CCR5 (Fluorochrome APC-Cy7; BD Biosciences, Ca# 557755) and isotype control (Fluorochrome APC-Cy7; BioLegend, 400128). The stained macrophages were then washed with DPBS-BSA-NaN_3_ prior to running on LSR Fortessa flow cytometer (BD Biosciences, Franklin Lakes, NJ, USA) and analyzed using FCS Express version 7 (DeNovo Software, Pasadena, CA, USA).

### 2.7 HIV-1 late reverse transcription (RT) products copy number assay

Untreated control and BAY 60-6583-pretreated MDMs were infected with HIV-1 AD8 or HIV-Luc-V, as described in the HIV-1 infection assays. Total cellular DNA was extracted using the QIAamp DNA Mini Kit (QIAGEN, Cat# 51304), according to the manufacturer’s instructions. HIV-1 late RT products were quantified using either quantitative PCR (qPCR) or digital PCR (dPCR).

qPCR was performed using TaqMan Universal PCR Master Mix (Thermo Fisher Scientific, Cat# 4304437). HIV-1 late RT products were amplified using the forward primer MH531 (5′-TGTGTGCCCGTCTGTTGTGT-3′), reverse primer MH532 (5′-GAGTCCTGCGTCGAGAGAGC-3′), and probe LRT-P (5′-FAM-CAGTGGCGCCCGAACAGGGA-TAMRA-3′), as previously described (Butler et al., 2001). However, to amplify HIV-Luc-V, the reverse primer MH532 was modified to 5’-GAGTCCTGCGTCGAGAGATC-3’ via a G-to-T substitution in nucleotide 19. The human RNase P gene was quantified using the TaqMan RNase P Detection Reagents Kit (Thermo Fisher Scientific, Cat# 4316831) as an internal reference for cellular DNA normalization. Plasmid DNA standards corresponding to HIV-1 AD8 or HIV-Luc-V were prepared at concentrations ranging from 10 to 1 × 10^6^ copies and analyzed in duplicate, together with no-template controls. Amplification was performed using a QuantStudio 7 Pro Real-Time PCR System (Thermo Fisher Scientific) under the following conditions: 50 °C for 2 min and 95 °C for 10 min, followed by 40 cycles of 95 °C for 15 s and 60 °C for 1 min. HIV-1 late RT and RNase P copy numbers were determined from their respective standard curves.

dPCR was performed using the QIAcuity Eight Digital PCR System (QIAGEN, Hilden, Germany) with QIAcuity Nanoplate 8.5k 96-well (Cat# 250021) and the QIAcuity High Multiplex Probe PCR Kit (Cat# 250134) according to manufacturer’s instructions. Primer and probe sequences were identical to those used for qPCR. Thermal cycling consisted of 95 °C for 2 min, followed by 40 cycles of 95 °C for 15 s and 60 °C for 30 s. Following initial imaging of the initial cycle, an additional 20 cycles were performed under identical conditions before final imaging. HIV-1 late RT products were quantified in technical triplicate. Positive partition thresholds were manually established using negative and non-template controls. Absolute target concentrations were calculated using Poisson statistics in the QIAcuity Software Suite.

For both methods, late RT levels were normalized to RNase P and expressed as copies per 1,000 cells.

### 2.8 Cell-free HIV RT enzyme activity assay

HIV RT activity in control and BAY 60-6583 samples was measured using a cell-free HIV Reverse Transcriptase Assay Kit (ProFoldin, Cat# HIV100KE) according to the manufacturer’s instructions. Briefly, serial dilutions of BAY 60-6583 were prepared to achieve final assay concentrations of 6.25 µM, 12.5 µM, 25 µM, 50 µM, and 100 µM. All BAY 60-6583 samples were diluted and added in equal volume of DMSO to the assay. Additionally, Triton X-100 was added at 0.01% final concentrations to prevent BAY 60-6583 aggregation. All samples were run as duplicates and a no-template control (NTC) was included to determine baseline fluorescence. The amount of synthesized double-stranded DNA was measured using a Tecan Spark microplate reader (Morrisville NC) at an excitation wavelength of 485 nm and an emission wavelength of 535 nm. Final data analysis was performed by subtracting the background reading of NTC from all experimental values.

### 2.9 Western blotting

Whole-cell lysate was collected using 1X RIPA lysate supplemented with 1X phosphatase and protease inhibitors. The protein concentration was determined using Micro BCA assay and loaded equal amounts to Thermo Fisher Scientific NuPAGE 4–12% Bis-Tris gels (Cat# NP0336BOX) and ran using MOPS (Cat# NP0001) or MES (Cat# NP0002) SDS Running Buffer. Then transferred onto a 0.45 µm nitrocellulose membrane and blocked in 5% milk solution in PBS with 0.1% Tween 20 (PBS-T) for 1 hour at room temperature. The membranes were incubated overnight at 4 °C with primary antibodies: Protein Kinase A (PKA; Cell Signaling, Cat# 9621) diluted 1:1000, SAM domain and HD domain-containing protein 1 (SAMHD1; Cell Signaling, Cat# 12361) diluted 1:1000, p-SAMHD1 (Cell Signaling, Cat# 89930) diluted 1:1000, p21 Waf1/Cip1 (12D1) (Cell Signaling, Cat# 2947) diluted 1:1000, p-p21 (Invitrogen, Cat# PA5-37519) diluted 1:1000, PP2A B Subunit (100C1) (Cell Signaling, Cat# 2290) diluted 1:1000, and β-Actin (Sigma-Aldrich, Cat# A5316) diluted 1:5000. Afterwards, the membranes were washed three times in PBS-T and incubated with secondary antibody conjugated with horseradish peroxidase (GE Healthcare, Chicago, IL, USA) for 1 hour at room temperature. Then washed three times in PBS-T and treated with Amersham ECL Prime Western Blotting Detection Reagent (Cytiva, Cat# RPN2236) prior to visualizing the protein bands on Chemiluminescent Western Blot Imager Azure 300 (Azure Biosystems, Dublin, CA). The intensity of the band was analyzed by Fiji (Schindelin et al., 2012).

### 2.10 Statistical analysis

All data represented as mean ± standard deviation (SD). Statistical differences were evaluated using Graph Pad Prism V10 software (GraphPad Software, La Jolla, CA) one-way/two-way ANOVA with multiple comparisons. A p-value of less than 0.05 indicated statistical significance (p < 0.05 [*], p < 0.01 [**], p < 0.001 [***], p < 0.0001 [****]).

## 3. Results

### 3.1 BAY 60-6583 dose-dependently inhibit HIV-1 infection in human MDMs

To evaluate the antiviral activity of BAY 60-6583 against HIV-1, human MDMs were pretreated with increasing concentrations of BAY 60-6583 for 1, 2, or 3 days before infection with VSV-G-pseudotyped HIV-1 expressing luciferase (HIV-Luc-V). BAY 60-6583 pretreatment inhibited single-round HIV-1 infection in a dose-dependent manner, with 2 days of pretreatment producing greater inhibition than 1 day of treatment. Notably, 10 µM BAY 60-6583 suppressed viral infection by more than 90% following 2 days of pretreatment (Fig. 1A).

**Figure 1.**
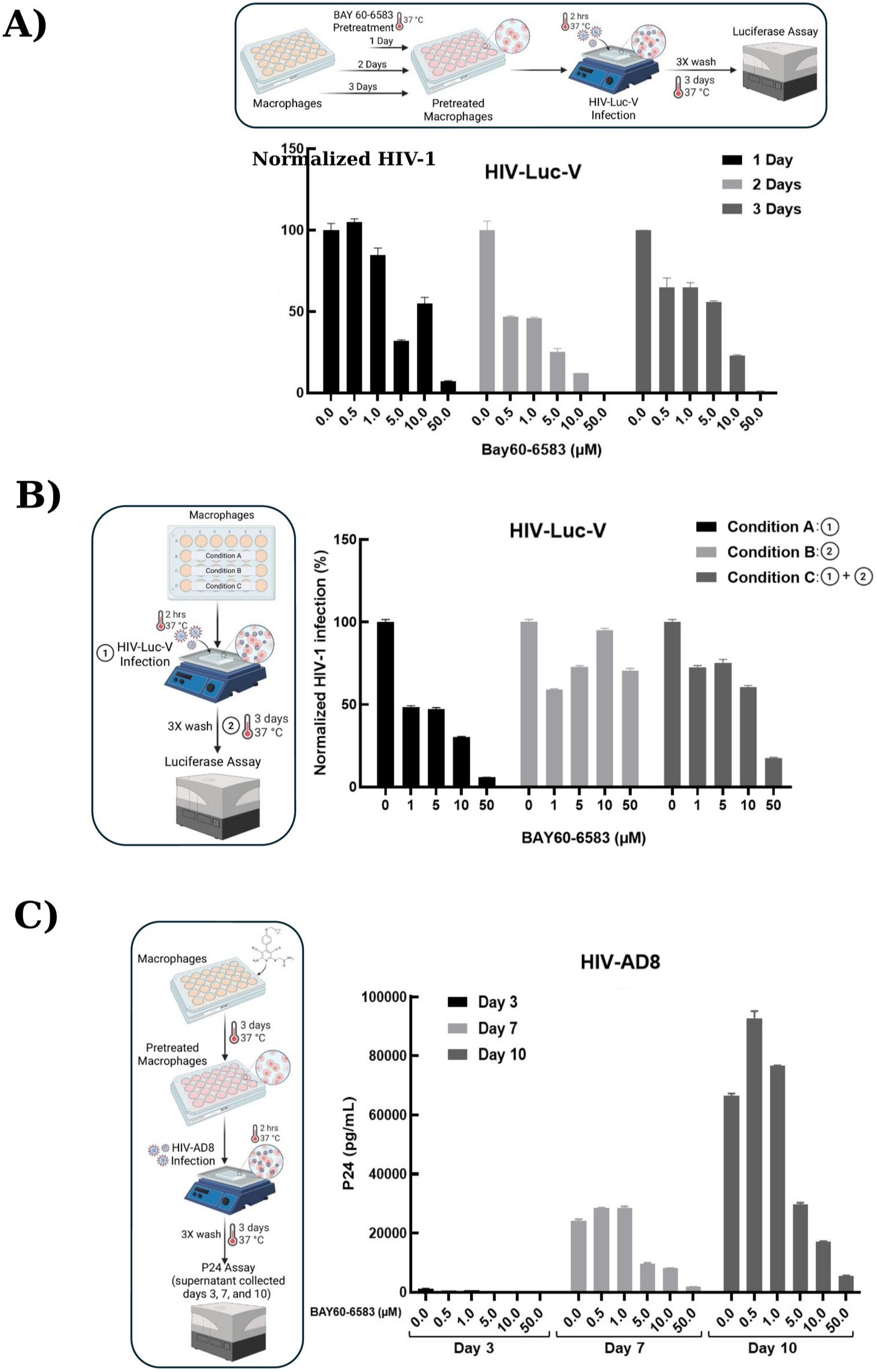
BAY 60-6583 dose-dependently inhibits HIV-1 infection in human primary macrophages. MDMs were treated with BAY 60-6583 at the indicated concentrations before, during, or after HIV-1 infection. Viral infection was assessed by luciferase reporter activity or HIV-1 p24 antigen ELISA. **(A)** Schematic representation of the pretreatment protocol (*Created in BioRender. Sui, H. (2027)* https://BioRender.com/4n8qnoh) and corresponding results. MDMs were pretreated with BAY 60-6583 for 1, 2, or 3 days before infection with VSV-G-pseudotyped HIV-1 expressing luciferase (HIV-Luc-V). Infection was quantified by luciferase activity. **(B)** Schematic representation of the treatment protocols (*Created in BioRender. Sui, H. (2027)* https://BioRender.com/rr7dmbg) and corresponding results. BAY 60-6583 was administered during the 2-h viral inoculation period only (condition A), after viral inoculation and maintained during subsequent culture (condition B), or during both viral inoculation and subsequent culture (condition C). HIV-Luc-V infection was quantified by luciferase activity. **(C)** MDMs were pretreated with BAY 60-6583 at the indicated concentrations before infection with replication-competent HIV-1 AD8 (*Created in BioRender. Sui, H. (2027)* https://BioRender.com/cny7u6q). Culture supernatants were collected at 3, 7, and 10 days post-infection (dpi), and HIV-1 p24 antigen levels were quantified by P24 ELISA assay. Data are presented as mean ± standard deviation (SD) of triplicate measurements (n = 3) from a representative donor. Similar results were obtained from three independent donors.

We next investigated whether BAY 60-6583 could inhibit HIV-1 infection when administered during or after viral inoculation. MDMs were treated with increasing concentrations of BAY 60-6583 under three conditions: treatment during the 2-h viral inoculation (condition A), treatment after viral inoculation with continued exposure during subsequent culture (condition B), or treatment during viral inoculation and subsequent culture (condition C). BAY 60-6583 reduced HIV-1 infection under all three conditions, with greater inhibition observed in condition A (Fig. 1B).

To determine whether the antiviral effect of BAY 60-6583 extended to replication-competent HIV-1, MDMs were pretreated with increasing concentrations of BAY 60-6583 before infection with the macrophage-tropic HIV-1 strain AD8. BAY 60-6583 pretreatment reduced extracellular HIV-1 p24 antigen production in a dose-dependent manner, with the inhibitory effect maintained through day 10 post-infection (Fig. 1C).

To determine whether the antiviral activity of BAY 60-6583 extends to other primary human immune cells, we evaluated its effects on HIV-Luc-V infection in primary CD4+ T cells and monocyte-derived iDCs. In contrast to the inhibition observed in MDMs, BAY 60-6583 pretreatment increased HIV-Luc-V infection in both CD4+ T cells and iDCs in a concentration-dependent manner (Supplementary Fig. S1A and B). At the highest concentrations tested, HIV-1 reporter activity increased to approximately 240% and 300% of infection controls in CD4+ T cells and iDCs, respectively. These findings reveal distinct cell-type-dependent responses to BAY 60-6583, with antiviral activity observed in MDMs but enhanced HIV-1 reporter infection in the other primary immune cell populations examined.

These findings demonstrate that BAY 60-6583 pretreatment inhibits both replication competent and single round infection virus in primary human macrophages, with antiviral activity observed across different treatment schedules.

### 3.2 BAY 60-6583 does not substantially impair HIV-1 binding or VSV-G-mediated viral fusion in human primary macrophages

To identify the stage of the HIV-1 replication cycle affected by BAY 60-6583, we first investigated whether BAY 60-6583 interferes with viral attachment to macrophages. MDMs were pretreated with 25 or 50 µM BAY 60-6583 for 48 h before exposure to either HIV-Luv-V or HIV-1 AD8. BAY 60-6583 pretreatment did not significantly affect viral binding at either concentration compared with untreated controls, regardless of virus type (Fig. 2A).

**Figure 2.**
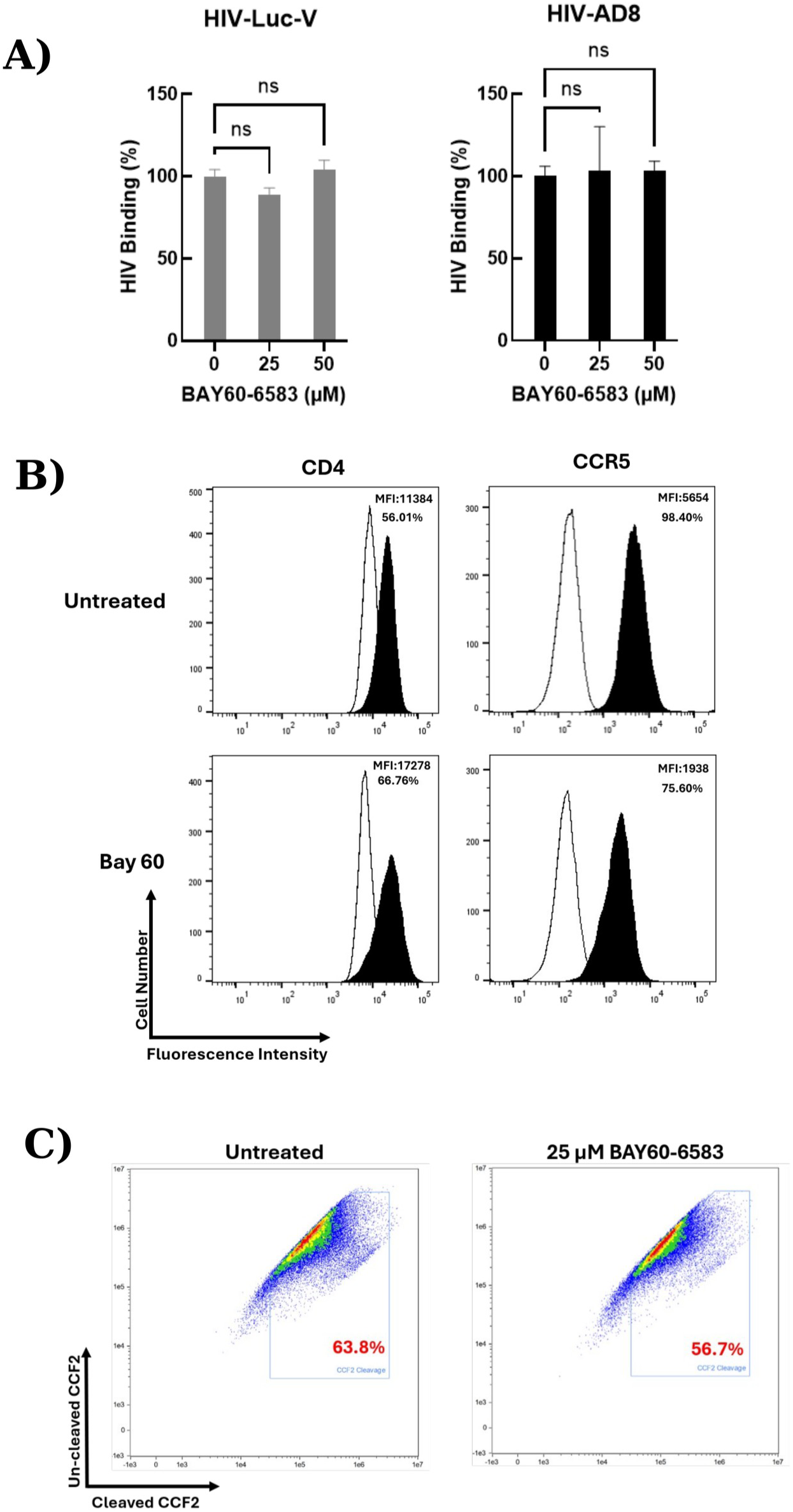
BAY 60-6583 pretreatment does not substantially impair HIV-1 binding or VSV-G-mediated viral fusion in human primary macrophages. **(A)** MDMs were pretreated with BAY 60-6583 (25 or 50 µM) for 48 h. Cells were subsequently incubated with HIV-Luc-V or HIV-1 AD8 at 4 °C for 2 h to assess viral binding. Following incubation, cells were thoroughly washed to remove unbound viral particles. Whole-cell lysates were collected, and cell-associated HIV-1 p24 antigen levels were quantified by ELISA. Data are representative of at least three independent donors. **(B)** Cell-surface expression of CD4 and CCR5 in untreated (upper panels) and BAY 60-6583-pretreated (lower panels) MDMs were assessed by flow cytometry. White histograms represent isotype controls, whereas black histograms indicate staining with CD4- or CCR5-specific antibodies. The x- and y-axes represent fluorescence intensity and cell count, respectively. The percentages of CD4- or CCR5-positive cells and their corresponding mean fluorescence intensities (MFIs) are indicated. Representative histograms from one donor are shown, with similar trends observed in three independent donor experiments. **(C)** MDMs were pretreated with BAY 60-6583 (25 µM) for 48 h and subsequently mock-infected or exposed to VSV-G-pseudotyped HIV-1 particles incorporating β-lactamase–Vpr (BlaM-Vpr) for 1 h at 37°C. Following viral exposure, cells were loaded with the fluorescent substrate CCF2-AM, and viral fusion was assessed by imaging flow cytometry using the BlaM-Vpr fusion assay. Mock-infected cells served as negative controls for establishing background gating. Representative dot plots from three independent experiments are shown.

We next examined whether BAY 60-6583 treatment affected the surface expression of CD4 and CCR5, the primary receptor and coreceptor required for HIV-1 AD8 entry. Flow cytometric analysis revealed an increase in the percentage of CD4-positive macrophages following BAY 60-6583 pretreatment (56.01% in untreated cells versus 66.76% in treated cells), accompanied by an increase in mean fluorescence intensity (MFI; 11,384 versus 17,278). In contrast, the percentage of CCR5-positive cells decreased from 98.40% to 75.60%, with a corresponding reduction in MFI from 5,654 to 1,938 (Fig. 2B). These findings indicate that BAY 60-6583 differentially modulates CD4 and CCR5 surface expression. However, these changes did not detect a reduction in HIV-1 AD8 binding (Fig. 2A).

To further investigate whether BAY 60-6583 affects viral membrane fusion, we performed a fusion assay using VSV-G-pseudotyped incorporating β-lactamase–Vpr (HIV-VSVG-BLaM) to assess viral fusion independently of CD4/CCR5-mediated entry. Fusion-associated cleavage of the CCF2 substrate was quantified using imaging flow cytometry. The percentages of cells exhibiting CCF2 cleavage were 63.8% and 56.7% in untreated and BAY 60-6583-treated macrophages (Fig. 2C). This difference was not statistically significant, indicating that BAY 60-6583 pretreatment did not substantially impair VSV-G-mediated viral fusion under the conditions examined.

Collectively, these findings demonstrate that BAY 60-6583 does not significantly affect HIV-1 binding or VSV-G-mediated viral fusion in human primary macrophages, despite differential changes in CD4 and CCR5 surface expression. This suggests antiviral activity via post-entry restriction mechanism.

### 3.3 BAY 60-6583 suppresses HIV-1 reverse transcription and promotes SAMHD1 dephosphorylation in human primary macrophages

Having established that BAY 60-6583 pretreatment does not substantially impair viral binding or VSV-G-mediated fusion, we next investigated whether BAY 60-6583 restricts HIV-1 infection at the reverse transcription stage. HIV-1 late RT products were quantified by qPCR, BAY 60-6583 pretreatment significantly reduced the accumulation of late RT products following infection with either HIV-Luc-V or HIV-AD8 (Fig. 3A), indicating that BAY 60-6583 suppresses HIV-1 reverse transcription in human primary macrophages.

**Figure 3.**
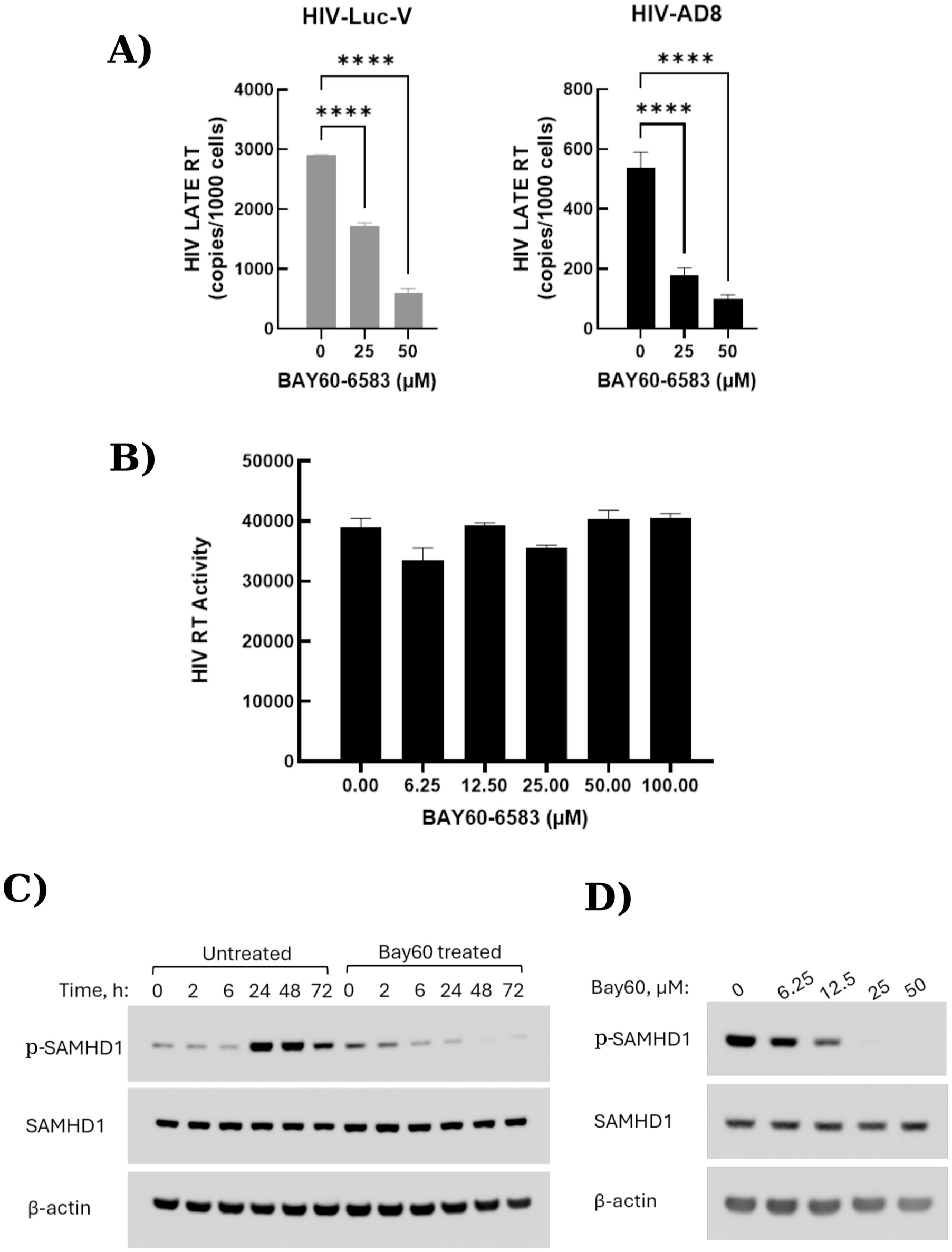
BAY 60-6583 suppresses HIV-1 late reverse transcription and reduces SAMHD1 phosphorylation in human primary macrophages. **(A)** MDMs were pretreated with BAY 60-6583 (25 or 50 µM) for 48 h. Cells were subsequently infected with HIV-Luc-V (500 ng p24/mL) or HIV-1 AD8 (1,500 TCID_50_ per 10^6^ cells) for 2 h at 37°C. Following inoculation, cells were thoroughly washed to remove unbound viral particles. Total cellular DNA was extracted at 48 h post-infection, and HIV-1 late RT products were quantified by quantitative real-time PCR (qPCR). Late RT copy numbers were normalized to cellular RNase P copy numbers. Data are representative of three independent donors. Statistical significance was determined by one-way ANOVA with multiple-comparison testing. ****P < 0.0001. **(B)** The effect of BAY 60-6583 on HIV-1 reverse transcriptase enzymatic activity was evaluated using a cell-free HIV-1 RT activity assay. BAY 60-6583 was tested at final concentrations of 6.25, 12.5, 25, 50, and 100 µM according to the manufacturer’s instructions. RT enzymatic activity was measured in the presence or absence of BAY 60-6583. **(C)** Time-dependent changes in SAMHD1 phosphorylation following BAY 60-6583 treatment were examined by Western blot analysis. MDMs were seeded in 6-well plates and treated with BAY 60-6583 (25 µM). Total cellular lysates were collected from treated and untreated cells at the indicated point over 72 h. Immunoblotting was performed using antibodies against p-SAMHD1, total SAMHD1, and β-actin. β-Actin served as a loading control. Representative immunoblots from one of three donors are shown. **(D)** Concentration-dependent changes in p-SAMHD1 following BAY 60-6583 treatment were assessed by Western blot analysis. MDMs were treated with BAY 60-6583 at the indicated concentrations, and total cellular lysates were collected after 24 h of treatment. Immunoblotting was performed using antibodies against p-SAMHD1, total SAMHD1, and β-actin. Representative immunoblots from one of three donors are shown.

To determine whether BAY 60-6583 directly inhibits HIV-1 reverse transcriptase enzymatic activity, we performed a cell-free HIV-1 RT activity assay in the presence of increasing concentrations of BAY 60-6583. No significant reduction in RT enzymatic activity was observed at any of the concentrations tested compared with untreated controls (Fig. 3B). These findings suggest that the suppression of late RT products is unlikely from direct inhibition of HIV-1 reverse transcriptase enzymatic activity.

Given the absence of direct reverse transcriptase inhibition, we next investigated whether BAY 60-6583 modulates cellular restriction factors involved in HIV-1 RT. SAMHD1 is a well-characterized host restriction factor that limits HIV-1 RT in myeloid cells, in part through its regulation of intracellular dNTP availability (Laguette et al., 2011; Lahouassa et al., 2012). Phosphorylation of SAMHD1 at threonine 592 (T592) is associated with reduced HIV-1 restriction activity (Cribier et al., 2013; White et al., 2013), we examined the phosphorylation status of SAMHD1 following BAY 60-6583 treatment. Western blot analysis revealed a time-dependent reduction in phosphorylated SAMHD1 (p-SAMHD1), detectable within 24 h of treatment and maintained for up to 72 h (Fig. 3C). Furthermore, BAY 60-6583 reduced SAMHD1 phosphorylation in a concentration-dependent manner, with a pronounced decrease in p-SAMHD1 observed at 25 µM, the concentration used in most subsequent experiments (Fig. 3D).

Collectively, these data show that BAY 60-6583 suppresses HIV-1 RT without directly inhibiting HIV-1 reverse transcriptase activity under the conditions tested. The accompanying reduction in SAMHD1 phosphorylation suggests that BAY 60-6583 may enhance SAMHD1-associated antiviral restriction, providing a potential host-mediated mechanism underlying its inhibition of HIV-1 reverse transcription in primary macrophages.

### 3.4 BAY 60-6583 activates PKA-associated signaling and implicates p21 and phosphatase activity in SAMHD1 dephosphorylation

To investigate the molecular mechanisms underlying BAY 60-6583-induced SAMHD1 dephosphorylation, we first examined whether BAY 60-6583 activates the cAMP–protein kinase A (PKA) signaling pathway. MDMs were treated with 25 µM BAY 60-6583, and whole-cell lysates were collected at 0, 5, 15, 30, and 60 min after treatment. Western blot analysis using an antibody against phosphorylated PKA substrates revealed a rapid increase in substrate phosphorylation, detectable as early as 5 min after treatment (Fig. 4A). These results indicate rapid activation of PKA-associated signaling following BAY 60-6583 exposure, implicating that the signaling is through the A2B adenosine receptor.

**Figure 4.**
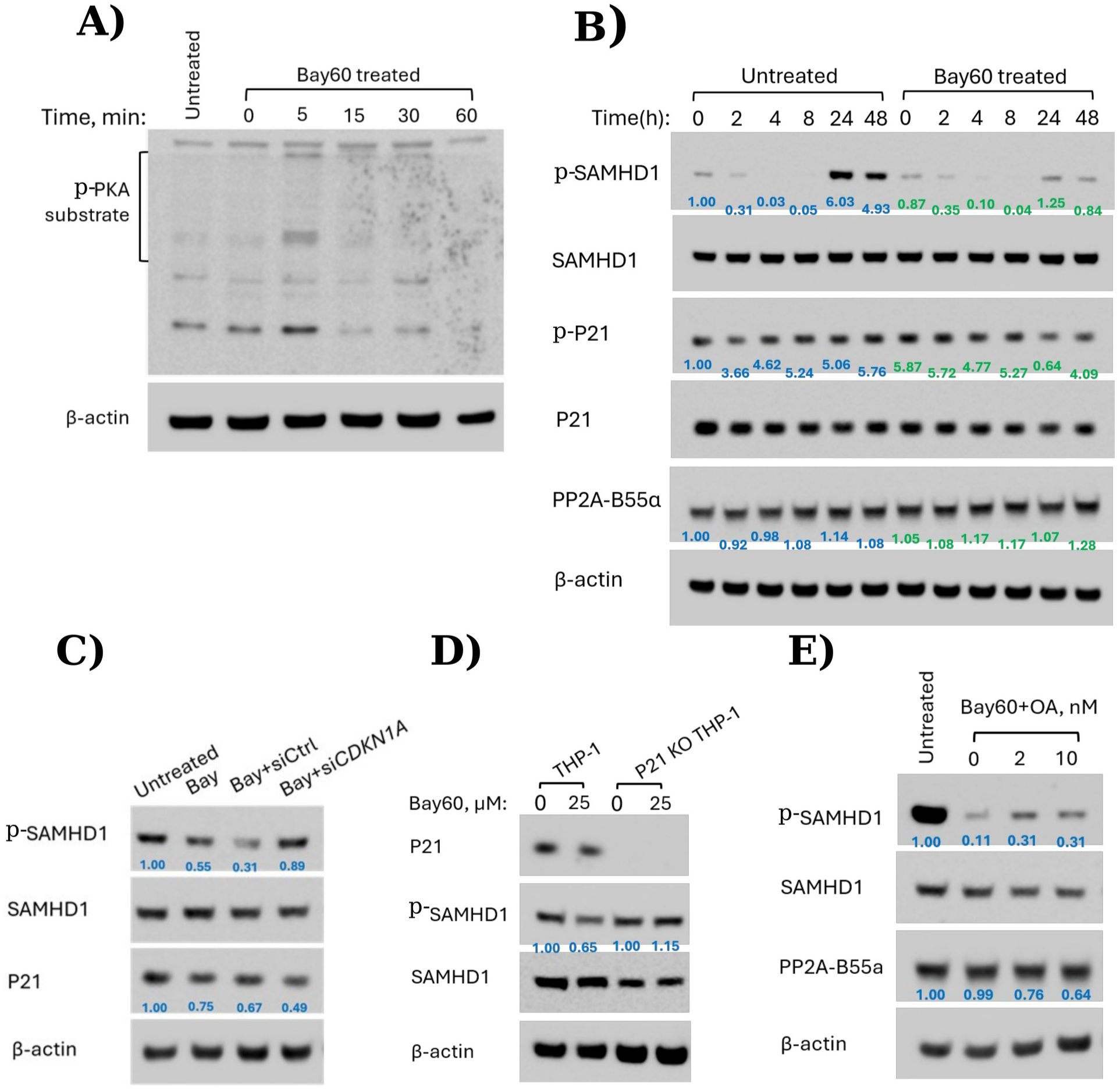
BAY 60-6583 activates PKA-associated signaling and implicates p21 and phosphatase activity in SAMHD1 dephosphorylation. **(A)** MDMs were seeded in 6-well plates at 1 × 10^6^ cells/well and treated with BAY 60-6583 (25 µM). Whole-cell lysates were collected at 0, 5, 15, 30, and 60 min after treatment and subjected to Western blot analysis using an antibody against phosphorylated PKA substrates. β-Actin was used as a loading control. Representative blots from at least three independent donors are shown. **(B)** MDMs were treated with BAY 60-6583 (25 µM), and whole-cell lysates were collected at the indicated time points from untreated and BAY 60-6583-treated cells. Protein expression was analyzed by Western blotting using antibodies against phosphorylated p-SAMHD1, total SAMHD1, phosphorylated p21 (p-p21), total p21, PP2A-B55α, and β-actin. Densitometric analysis was performed, and normalized band intensity ratios of p-SAMHD1/SAMHD1, p-p21/p21, and PP2A-B55α/β-actin are indicated in the figure. Representative blots from one of three independent donors are shown. **(C)** MDMs were seeded in 12-well plates and transfected with non-targeting control siRNA (siCtrl) or *CDKN1A*-targeting siRNA (siCDKN1A) according to the manufacturer’s instructions. At 48 h post-transfection, cells were treated with BAY 60-6583 (10 µM) for an additional 24 h. Whole-cell lysates were collected and analyzed by Western blotting using antibodies against p-SAMHD1, total SAMHD1, p21, and β-actin. Normalized band intensity ratios of p-SAMHD1/SAMHD1 and p21/β-actin are indicated in the figure. Representative blots from one of three independent donors are shown. **(D)** Parental THP-1 and p21-knockout (p21-KO) THP-1 cells were differentiated into macrophage-like cells by treatment with PMA at 15 ng/mL for 3 days, followed by a 24-h recovery period in PMA-free RPMI 10 medium. Cells were subsequently treated with BAY 60-6583 (25 µM) for 24 h. Whole-cell lysates were collected and subjected to Western blot analysis using antibodies against p21, p-SAMHD1, total SAMHD1, and β-actin. Normalized band intensity ratios of p-SAMHD1/SAMHD1 are indicated in the figure. **(E)** MDMs were treated with BAY 60-6583 (25 µM) for 24 h. Okadaic acid (OA; 0, 2, or 10 nM) was added 22 h after initiation of BAY 60-6583 treatment and maintained for the final 2 h. Cells were then lysed in RIPA buffer and analyzed by Western blotting using antibodies against p-SAMHD1, total SAMHD1, PP2A-B55α, and β-actin. Normalized band intensity ratios of p-SAMHD1/SAMHD1 and PP2A-B55α/β-actin are indicated in the figure. Representative blots from one of three independent donors are shown.

We then examined potential downstream regulators of SAMHD1 phosphorylation. SAMHD1 phosphorylation at threonine 592 (T592) is regulated by cyclin-dependent kinases, including CDK1 and CDK2, whereas PP2A complexes containing the B55α regulatory subunit have been implicated in SAMHD1 dephosphorylation (Cribier et al., 2013; Schott et al., 2018; White et al., 2013). Because p21 (CDKN1A) is a cyclin-dependent kinase inhibitor, we hypothesized that p21 and PP2A-B55α might contribute to BAY 60-6583-mediated regulation of SAMHD1 phosphorylation. Time-course Western blot analysis confirmed a reduction in phosphorylated SAMHD1 (p-SAMHD1) beginning approximately 24 h after treatment (Fig. 4B). The ratio of phosphorylated p21 to total p21 (p-p21/p21) exhibited a distinct temporal pattern following BAY 60-6583 treatment. At the early point, the normalized p-p21/p21 ratio increased from 3.66 in untreated macrophages to 5.72 in BAY 60-6583-treated cells, representing an approximately 1.6-fold increase. In contrast, at 24 h, the ratio decreased markedly to 0.64 in BAY 60-6583-treated macrophages compared with 5.06 in untreated controls, corresponding to an approximately 87% reduction. These findings indicate that BAY 60-6583 induces a biphasic change in p21 phosphorylation, characterized by an early increase followed by pronounced dephosphorylation at 24 h (Fig. 4B).

To determine the contribution of p21 to SAMHD1 dephosphorylation, we performed siRNA-mediated p21 knockdown in primary MDMs. Western blot analysis confirmed a partial reduction in p21 protein expression, approximately 50% relative to untreated cells and 27% relative to cells transfected with non-targeting control siRNA. Despite this partial knockdown, p21 depletion was associated with a 2.87-fold increase in p-SAMHD1 levels compared with BAY 60-6583-treated cells transfected with control siRNA (Fig. 4C). These findings suggest that p21 contributes to the reduction in SAMHD1 phosphorylation following BAY 60-6583 treatment.

To further assess the requirement for p21, we examined parental THP-1 cells and p21-knockout (KO) THP-1 cells following PMA-induced macrophage differentiation. Western blot analysis confirmed the absence of detectable p21 protein in the KO cells. In parental THP-1-derived macrophages, BAY 60-6583 treatment modestly reduced total p21 expression and decreased SAMHD1 phosphorylation by approximately 35% relative to untreated controls. By contrast, BAY 60-6583 treatment did not produce an appreciable change in SAMHD1 phosphorylation in p21-KO THP-1-derived macrophages (Fig. 4D). Together with the siRNA results in primary MDMs, these observations provide complementary evidence supporting the involvement of p21 in BAY 60-6583-associated SAMHD1 dephosphorylation.

Next, we investigated the potential contribution of PP2A-associated phosphatase activity. Although siRNA targeting *PPP2R2A*, which encodes PP2A-B55α, partially reduced PP2A-B55α protein expression, the effects on SAMHD1 phosphorylation were not consistently observed across independent donors. We therefore examined the effects of OA, an inhibitor of PP2A and other serine/threonine phosphatases. Treatment with OA at 2 or 10 nM increased p-SAMHD1 levels in BAY 60-6583-treated MDMs, with normalized signals reaching approximately 2.81-fold relative to BAY 60-6583 treatment alone (Fig. 4E). These findings suggest that OA-sensitive phosphatase activity contributes to the regulation of SAMHD1 phosphorylation following BAY 60-6583 treatment.

In summary, these findings indicate that BAY 60-6583 rapidly activates PKA-associated signaling and induces subsequent changes in p21 phosphorylation, PP2A-B55α expression, and SAMHD1 phosphorylation. Functional analyses using p21 knockdown and knockout models support an important role for p21 in BAY 60-6583-associated SAMHD1 dephosphorylation, while pharmacological inhibition implicates OA-sensitive phosphatase activity in this process.

### 3.5 p21 and PP2A-B55α contribute to BAY 60-6583-mediated inhibition of HIV-1 infection

To further investigate the mechanisms underlying the antiviral activity of BAY 60-6583, we first examined the involvement of A2B adenosine receptor signaling using the receptor antagonist GS-6201. MDMs were treated with BAY 60-6583 (10 µM) in the presence of increasing concentrations of GS-6201 (0–10 µM), followed by infection with HIV-Luc-V. GS-6201 dose-dependently attenuated BAY 60-6583-mediated inhibition of HIV-1 infection, with approximately a two-fold increase in luciferase activity observed at 3 µM GS-6201 compared with BAY 60-6583 treatment alone (Fig. 5A). These findings support the involvement of A2B adenosine receptor signaling in the antiviral activity of BAY 60-6583.

**Figure 5.**
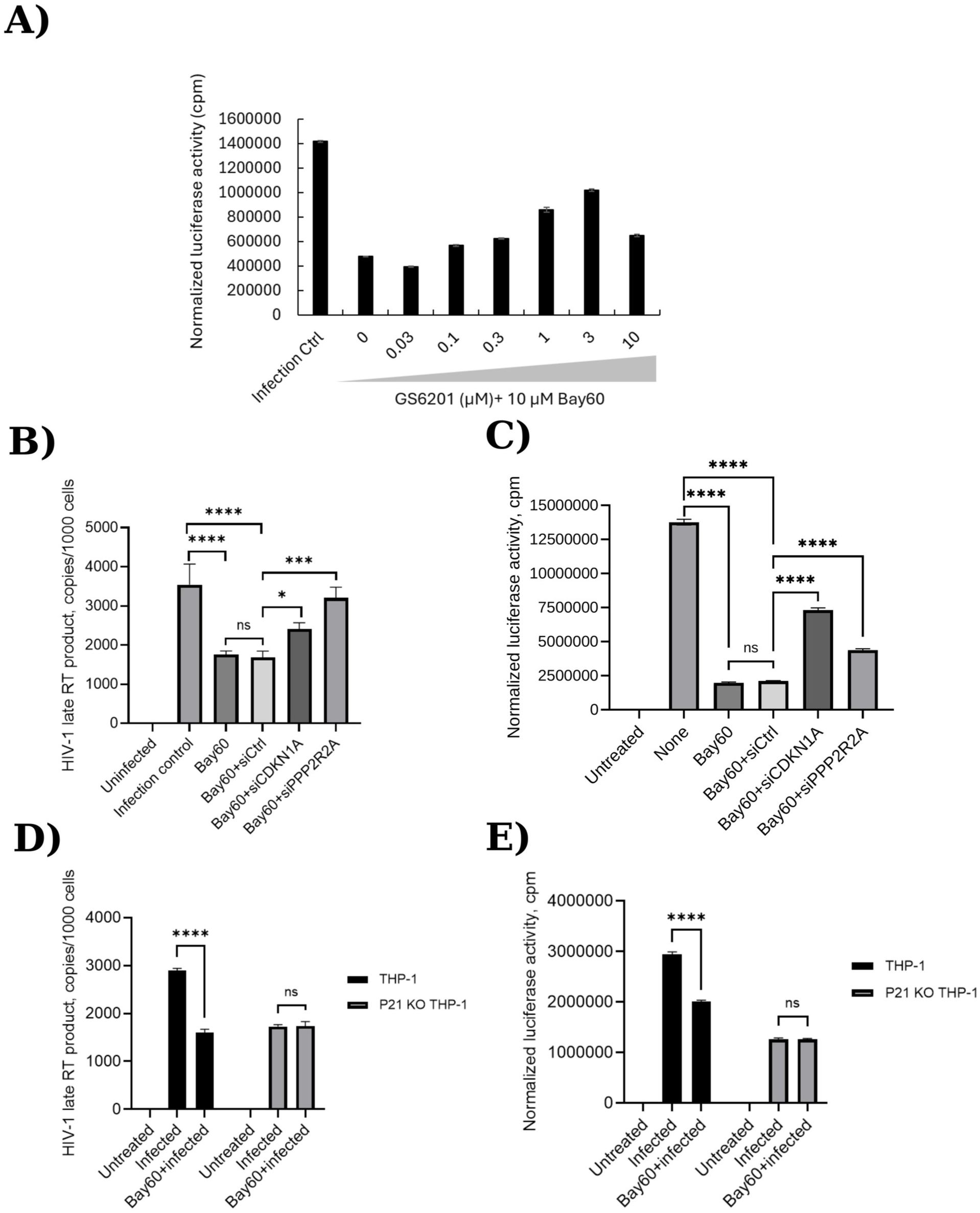
p21 and PP2A-B55α contribute to BAY 60-6583-mediated inhibition of HIV-1 infection. **(A)** MDMs were seeded in 24-well plates at 3 × 10^5^ cells/well and treated with BAY 60-6583 (10 µM) in the presence or absence of increasing concentrations of the A2B adenosine receptor antagonist GS-6201 (0–10 µM) for 48 h. Cells were subsequently infected with HIV-Luc-V at 500 ng p24/mL. At 48 h post-infection, cells were lysed, and luciferase activity was measured and normalized to the total protein concentration of each sample. Data as shown are representative of three independent donors. **(B)** MDMs were seeded in 24-well plates and transfected with siRNAs targeting *CDKN1A* (p21) or *PPP2R2A* (PP2A-B55α), or with non-targeting control siRNA (siCtrl). At 48 h post-transfection, cells were treated with BAY 60-6583 (10 µM) for an additional 48 h, followed by infection with HIV-Luc-V (500 ng p24/mL). At 72 h post-infection, cell pellets were collected, and total genomic DNA was extracted. HIV-1 late RT products were quantified by digital PCR, normalized to the RNase P reference gene, and expressed as copies per 1,000 cells. Data is presented from three independent donors. Statistical significance was determined by one-way ANOVA with multiple-comparison testing **(C)** MDMs were transfected, treated with BAY 60-6583, and infected with HIV-Luc-V as described in panel B. At 72 h post-infection, cells were lysed, and HIV-1 luciferase activity was measured and normalized to the total protein concentration of each sample. Data is presented from three independent donors. Statistical significance was determined by one-way ANOVA with multiple-comparison testing. ****P < 0.0001; ns, not significant. **(D)** Parental THP-1 and p21-knockout (p21-KO) THP-1 cells were differentiated into macrophage-like cells and treated with BAY 60-6583 (25 µM) for 48 h, followed by HIV-Luc-V infection. At 48h after infection, cells were collected for genomic DNA extraction, and HIV-1 late RT products were quantified by digital PCR. Statistical significance was determined by one-way ANOVA with multiple-comparison testing. ****P < 0.0001; ns, not significant. **(E)** Parental and p21-KO THP-1-derived macrophages were treated with BAY 60-6583 and infected with HIV-Luc-V as described in panel D. Following infection, cells were lysed, and HIV-1 luciferase activity was measured. Statistical significance was determined by one-way ANOVA with multiple-comparison testing. ****P < 0.0001; ns, not significant.

We further investigated whether p21 and PP2A-B55α contribute to BAY 60-6583-mediated HIV-1 restriction using siRNA-mediated knockdown of *CDKN1A* and *PPP2R2A*, respectively. Knockdown efficiency was confirmed by Western blot analysis using samples from the same donor, as shown in Fig. 4C. In parallel experiments, MDMs were infected with HIV-Luc-V, and late reverse transcription (RT) products were quantified. BAY 60-6583 treatment, either alone or in combination with non-targeting control siRNA, reduced HIV-1 late RT products by at least 50% compared with untreated controls. In contrast, knockdown of *CDKN1A* or *PPP2R2A* partially reversed this inhibition, increasing late RT product levels by approximately 1.5-fold and 2.0-fold, respectively, compared with BAY 60-6583-treated control cells (Fig. 5B). Consistent with these observations, luciferase reporter assays demonstrated partial restoration of HIV-1 infection following *CDKN1A* or *PPP2R2A* knockdown, with approximately 3.5-fold and 2.0-fold increases in luciferase activity, respectively, relative to BAY 60-6583-treated cells transfected with control siRNA or Bay60-treated alone cells (Fig. 5C). These findings suggest that both p21 and PP2A-B55α contribute to BAY 60-6583-mediated suppression of HIV-1 reverse transcription and infection in primary macrophages.

To further confirm the requirement for p21, we also evaluated the antiviral activity of BAY 60-6583 in parental and p21-knockout (KO) THP-1 cells following PMA-induced macrophage differentiation. In parental THP-1-derived macrophages, BAY 60-6583 treatment reduced HIV-1 late RT product levels by approximately 50%. In contrast, no appreciable reduction in late RT products was observed in p21-KO THP-1-derived macrophages following BAY 60-6583 treatment compared with the same cell type with no BAY60 treatment (Fig. 5D). Consistent with these findings, luciferase reporter assays demonstrated that BAY 60-6583 inhibited HIV-1 infection in parental THP-1-derived macrophages but failed to produce a comparable inhibitory effect in p21-KO cells (Fig. 5E). These results provide additional genetic evidence supporting an important role for p21 in BAY 60-6583-mediated HIV-1 restriction.

All those data together support the involvement of A2B adenosine receptor signaling, p21, and PP2A-B55α in BAY 60-6583-mediated inhibition of HIV-1 infection. The complementary measurements of late RT products and luciferase reporter activity indicate that p21 and PP2A-B55α contribute to the antiviral response, while the loss of BAY 60-6583 activity in p21-KO THP-1-derived macrophages further supports a critical role for p21 in this signaling pathway.

## 4. Discussion

In the present study, we demonstrate that BAY 60-6583, a selective A2B adenosine receptor agonist, markedly restricts HIV-1 infection in primary human macrophages, primarily by inhibiting the reverse transcription stage of the viral replication cycle. This antiviral activity was observed against both VSV-G-pseudotyped HIV-1 and replication-competent HIV-1 AD8 and was associated with reduced phosphorylation of the host restriction factor SAMHD1 at threonine 592 (T592). Mechanistically, BAY 60-6583 rapidly activated PKA-associated signaling and induced changes in p21 phosphorylation. Furthermore, functional studies using siRNA-mediated knockdown demonstrated that both p21 and PP2A-B55α contribute to BAY 60-6583-mediated HIV-1 restriction, while the loss of antiviral responsiveness in p21-knockout THP-1-derived macrophages provided additional evidence for the involvement of p21. Collectively, these findings reveal a previously uncharacterized association between A2B receptor signaling, p21- and PP2A-B55α-associated regulatory mechanisms, and SAMHD1 phosphorylation, providing new insights into host-directed restriction of HIV-1 in macrophages.

An intriguing feature of BAY 60-6583-mediated HIV-1 restriction is the rapid initiation of its cellular effects. BAY 60-6583 is a selective agonist of the A2B adenosine receptor, whose signaling responses may vary depending on receptor expression and cellular context (Gao et al., 2014; Hinz et al., 2014). Although prolonged pretreatment enhanced its antiviral activity, substantial inhibition of HIV-1 infection was also observed when BAY 60-6583 was present only during the 2-h viral inoculation period and subsequently removed from the culture (Fig. 1). This finding suggests that transient exposure to BAY 60-6583 may initiate cellular responses that exert antiviral effects beyond the period of drug exposure. Consistent with rapid receptor-associated signaling, BAY 60-6583 increased phosphorylation of PKA-associated substrates within 5 min, followed by early changes in the accumulation of p21 phosphorylation (Fig. 4). Notably, reduced SAMHD1 T592 phosphorylation was detected at a later time point, suggesting that early signaling activation and subsequent modulation of host restriction factors represent temporally distinct events. These observations may also help explain why BAY 60-6583 exhibits antiviral activity when administered either before or after viral exposure, highlighting its potential relevance to both prophylactic and therapeutic strategies. However, further studies are needed to determine whether transient BAY 60-6583 exposure is sufficient to induce sustained SAMHD1 dephosphorylation and to identify the early signaling events responsible for the observed antiviral effects.

Another notable finding of this study is the cell-type-dependent effect of BAY 60-6583 on HIV-1 infection. Whereas BAY 60-6583 markedly inhibited HIV-1 infection in primary human MDMs, it increased HIV-1 reporter activity in primary CD4+ T cells and monocyte-derived immature iDCs (Supplementary Fig. S1). In MDMs, antiviral activity was observed against both VSV-G-pseudotyped HIV-1 and CCR5-tropic HIV-1 AD8, indicating that the inhibitory effect was not restricted to a specific viral envelope or entry pathway. Although the mechanisms underlying these cell-type-dependent responses remain unclear, they may reflect differences in A2B receptor expression, downstream signaling, or the regulation of intracellular restriction factors (Gao et al., 2014; Hinz et al., 2014). Variations in p21-mediated cyclin-dependent kinase regulation and PP2A-B55α-associated phosphatase activity could influence SAMHD1 phosphorylation and antiviral function. Given the established role of SAMHD1 in restricting HIV-1 reverse transcription in myeloid cells (Laguette et al., 2011), the contrasting responses of MDMs and iDCs are particularly interesting, since they all differentiate from human monocytes. Further investigation of these pathways across different immune cell populations may help identify the cellular determinants of BAY 60-6583-mediated HIV-1 restriction and clarify the implications of its cell-type-specific effects for potential therapeutic applications.

Our findings further identify p21 as an important contributor to BAY 60-6583-mediated HIV-1 restriction in macrophages. Both siRNA-mediated p21 knockdown in primary macrophages and genetic deletion of p21 in THP-1-derived macrophages attenuated BAY 60-6583-mediated SAMHD1 dephosphorylation and antiviral activity, providing complementary evidence for the functional involvement of p21. Previous studies have demonstrated that p21 restricts HIV-1 replication in macrophages, partly through suppression of intracellular dNTP biosynthesis (Allouch et al., 2013; Bergamaschi et al., 2009). Unlike previously described mechanisms associated with increased p21 expression, BAY 60-6583 did not induce *CDKN1A* transcription and was associated with a modest reduction in total p21 protein abundance. Interestingly, BAY 60-6583 induced an early increase in p21 Thr145 phosphorylation, preceding the subsequent reduction in SAMHD1 T592 phosphorylation. Previous studies have shown that Thr145 phosphorylation can influence p21 subcellular localization and its interactions with cyclin-dependent kinases (Rössig et al., 2001; Zhou et al., 2001). Consistent with our findings, Marcelino et al. reported early cytoplasmic accumulation of Thr145-phosphorylated p21 during sulforaphane-mediated HIV-1 restriction (Marcelino et al., 2026). However, whereas sulforaphane increased total p21 expression in primary macrophages but not in THP-1 cells, BAY 60-6583 treatment was associated with a modest reduction in total p21 abundance in both MDMs and THP-1 differentiated macrophages. These observations suggest that early p21 Thr145 phosphorylation may represent a shared feature of distinct antiviral responses, despite differences in the regulation of total p21 expression. Collectively, our findings support a role for p21 in BAY 60-6583-mediated HIV-1 restriction that does not require increased p21 expression and may involve post-translational regulation of p21 function. Nevertheless, the precise contribution of Thr145 phosphorylation of p21 to SAMHD1 regulation and HIV-1 restriction remains to be fully established.

In addition to p21-associated regulation, PP2A-B55α may also contribute to the control of SAMHD1 phosphorylation. Previous studies have identified PP2A holoenzymes containing the B55α regulatory subunit as mediators of SAMHD1 T592 dephosphorylation, counteracting CDK-dependent phosphorylation (Schott et al., 2018). In our study, PP2A-B55α was abundantly expressed in primary human macrophages, and its protein levels remained relatively unchanged following BAY 60-6583 treatment. Despite multiple transfection approaches, siRNA-mediated knockdown reduced PP2A-B55α expression by only 10–30% and did not consistently reverse BAY 60-6583-induced SAMHD1 dephosphorylation. The substantial residual expression of PP2A-B55α may have limited our ability to detect changes in SAMHD1 phosphorylation. Nevertheless, treatment with okadaic acid partially restored SAMHD1 T592 phosphorylation in BAY 60-6583-treated macrophages, supporting the involvement of an okadaic acid-sensitive phosphatase. Although okadaic acid is not specific for PP2A-B55α, functional experiments further demonstrated that PPP2R2A knockdown partially reversed BAY 60-6583-mediated inhibition of HIV-1 reverse transcription and infection. These findings support a functional contribution of PP2A-B55α to BAY 60-6583-mediated HIV-1 restriction, although its direct involvement in SAMHD1 dephosphorylation under these conditions remains to be established. Overall, our results suggest that BAY 60-6583 may modulate the balance between kinase-mediated phosphorylation and phosphatase-mediated dephosphorylation of SAMHD1.

Collectively, our findings suggest that BAY 60-6583-mediated HIV-1 restriction involves two potentially complementary regulatory mechanisms that may converge on SAMHD1 T592 phosphorylation. The first involves p21-associated regulation of cyclin-dependent kinases, which may influence SAMHD1 phosphorylation, whereas the second involves PP2A-B55α-associated phosphatase activity, which may facilitate SAMHD1 dephosphorylation. Rather than constituting a sequential signaling pathway, these mechanisms may contribute through distinct regulatory processes to the balance between SAMHD1 phosphorylation and dephosphorylation. Previous studies have demonstrated that cAMP/PKA signaling can modulate PP2A activity and promote the dephosphorylation of selected substrates (Leslie and Nairn, 2019). Notably, PKA-dependent activation of PP2A has been demonstrated for holoenzymes containing the B56δ regulatory subunit, rather than B55α-containing complexes (Ahn et al., 2007), suggesting that PP2A responses to cAMP/PKA signaling may depend on regulatory subunit composition. These findings raise the possibility that BAY 60-6583-induced PKA signaling influences phosphatase-dependent regulation in macrophages, although a direct connection between PKA activation and PP2A-B55α activity has not been established in our experimental system. Similarly, our data do not establish a direct regulatory interaction between p21 and PP2A-B55α. Nevertheless, the functional knockdown and knockout experiments support the involvement of both regulators in BAY 60-6583-mediated HIV-1 restriction. Thus, BAY 60-6583 may alter the balance of kinase- and phosphatase-associated regulatory processes in favor of reduced SAMHD1 T592 phosphorylation, thereby contributing to the suppression of HIV-1 reverse transcription in macrophages.

Beyond its mechanistic implications, the antiviral activity of BAY 60-6583 highlights the potential of targeting A2B adenosine receptor-associated signaling as a host-directed strategy against HIV-1 infection. Although BAY 60-6583 is an experimental pharmacological agonist with no established clinical application (Borea et al., 2018; Hinz et al., 2014), its ability to suppress HIV-1 infection in primary human macrophages warrants further investigation. Under our experimental conditions, no overt morphological abnormalities or apparent cell loss were observed at the concentrations tested. Future studies evaluating cellular viability, concentration-dependent toxicity, pharmacological selectivity, and systemic effects will be necessary to determine its therapeutic potential. These findings provide a rationale for further exploration of A2B receptor-associated signaling as a potential target for host-directed HIV-1 restriction.

## CRediT authorship contribution statement

**Rosana Wiscovitch-Russo:** Writing – review & editing, Writing – original draft, Visualization, Validation, Methodology, Formal analysis, Data curation. **Whitney Bruchey:** Methodology, Formal analysis, Data curation. **Qian Chen:** Methodology, Formal analysis, Data curation. **Jordan:** Methodology, Data curation. **Ming Hao:** Methodology, Data curation. **Thoai Dotrang**: Methodology, Data curation. **Adam Rupert:** Writing – review & editing, Methodology, Validation. **Sylvain Laverdure:** Writing – review & editing, Methodology, Validation. **Weizhong Chang:** Writing – review & editing, Methodology, Validation. **Tomozumi Imamichi:** Writing – review & editing, Supervision, Project administration, Funding acquisition, Data curation, Conceptualization. **Hongyan Sui:** Writing – review & editing, Writing – original draft, Visualization, Validation, Methodology, Formal analysis, Data curation, Supervision, Project administration, Conceptualization.

## Declaration of Competing Interest

The authors declare that they have no known competing financial interests or personal relationships that could have appeared to influence the work reported in this paper.

## Acknowledgements

The authors sincerely thank Dr. Veronique Nussenblatt for her support of this project. The following reagent was obtained through BEI Resources, NIAID, NIH: HIV-1 NL4-3 ΔEnv luciferase reporter plasmid (HRP-3418). The authors also thank Dr. John H. Sharifi (Le Moyne College, Syracuse, NY, USA) for generously providing the stable p21-knockout THP-1 cell lines. All illustrations were created using BioRender.com.

The content of this publication does not necessarily reflect the views or policies of the Department of Health and Human Services, nor does mentioning trade names, commercial products, or organizations imply endorsement by the U.S. Government. This project has been funded in whole or in part with federal funds from the National Cancer Institute, National Institutes of Health, under Contract No.75N91025F00012. This research was supported (in part) by the National Institute of Allergy and Infectious Diseases.

## Data Availability

Data will be made available on request.

## Supplementary Data

**Supplementary Figure S1.**
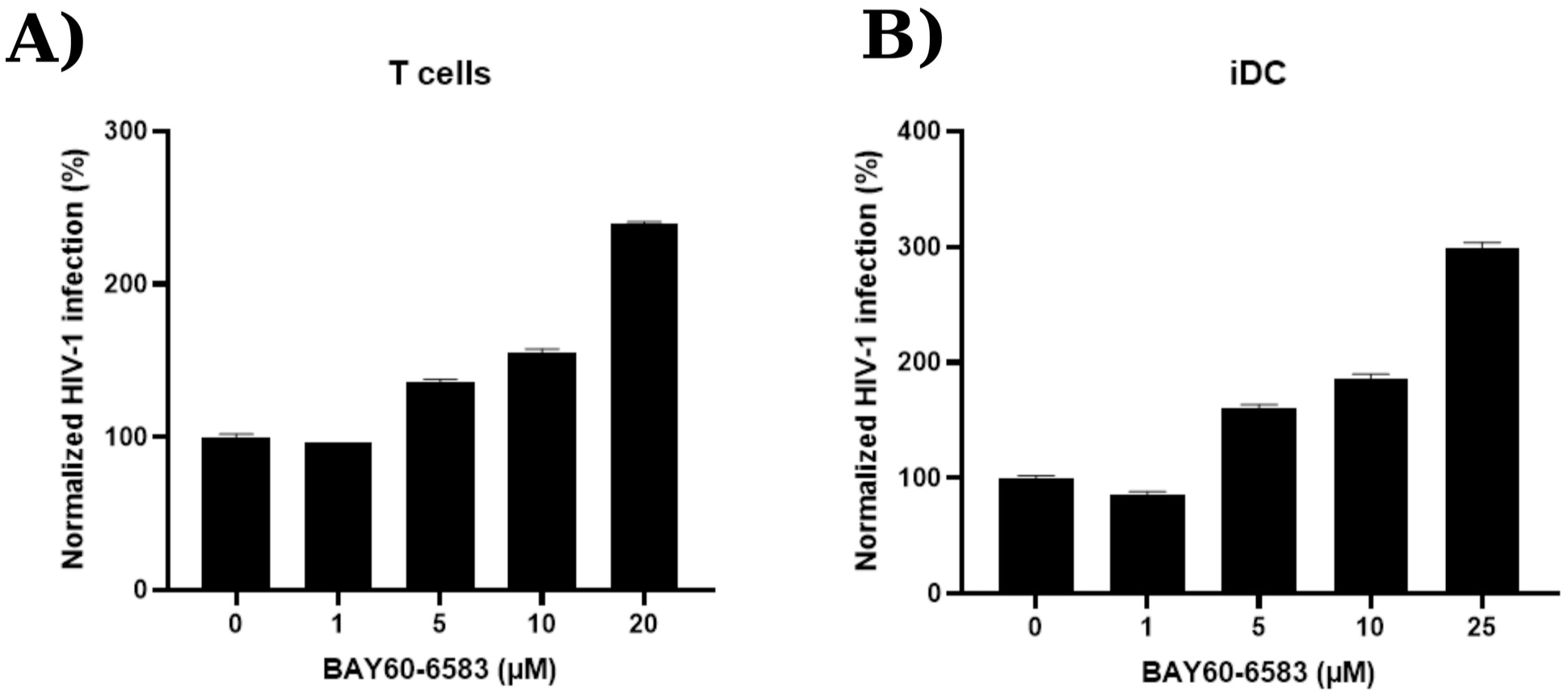
BAY 60-6583 enhances HIV-1 reporter infection in primary CD4+ T cells and immature dendritic cells. Primary human CD4+ T cells **(A)** and monocyte-derived immature dendritic cells (iDCs) **(B)** were pretreated with the indicated concentrations of BAY 60-6583 for 48 h before infection with VSV-G-pseudotyped HIV-1 luciferase reporter virus (HIV-Luc-V). HIV-1 infection was assessed by luciferase activity and expressed as a percentage of the corresponding untreated control, which was set to 100%. Data are representative of three independent donors.

## Notes

### Competing Interest Statement

The authors have declared no competing interest.

